# Posttraumatic stress disorder is associated with reduced behavioural and physiological adaptation to changes in threat controllability and predictability

**DOI:** 10.64898/2026.12.08.772160

**Authors:** Daniyal Rajput, Kim Felmingham, Chin-Hsuan Sophie Lin, Marta I. Garrido

**Affiliations:** Melbourne School of Psychological Sciences, The University of Melbourne, Melbourne, Australia; Graeme Clark Institute for Biomedical Engineering, The University of Melbourne, Australia; Melbourne Brain Centre Imaging Unit, The University of Melbourne, Australia; ARC Centre of Excellence in Quantum Biotechnology

**Keywords:** posttraumatic stress, PTSD, aversive learning, controllability, predictability, uncertainty, Volatile Kalman Filter, computational psychiatry

## Abstract

**BACKGROUND:** Posttraumatic stress disorder (PTSD) is associated with altered aversive learning, but little is known about how PTSD affects learning when both threat predictability and control over aversive outcomes vary.

**METHODS:** Fifty-nine adults (29 meeting the PCL-5 cutoff for PTSD and 30 healthy participants), completed a probabilistic aversive-learning task with varying cue–outcome predictability. In the controllable session, correct predictions reduced shock intensity, whereas in the uncontrollable session shock intensity was independent of prediction accuracy. We measured prediction accuracy, reaction time, subjective stress rating, and anticipatory skin conductance and used the Volatile Kalman Filter to model belief updating.

**RESULTS:** Participants with PTSD showed lower prediction accuracy and slower responses in highly predictable blocks. Controllability did not modulate reaction time in PTSD, whereas healthy participants were slower under control. Anticipatory skin conductance was elevated in PTSD and less differentiated across conditions. Healthy participants showed greater responses in unpredictable blocks under control and in moderately predictable and unpredictable blocks without control, relative to highly predictable blocks. Subjective stress ratings were best explained by belief uncertainty in PTSD and volatility in healthy participants under control, with the opposite pattern without control. Belief uncertainty best explained reaction time in PTSD across conditions. Volatility best explained skin conductance in PTSD under control. Learning rate–accuracy associations in highly predictable blocks were absent in PTSD.

**CONCLUSIONS:** PTSD was associated with reduced behavioural and autonomic adjustment to predictability and controllability and altered relationships between computational uncertainty and stress responses. These findings suggest reduced adaptation to changing environmental contingencies in PTSD.

## Introduction

Predictability and controllability shape how individuals anticipate and respond to threat [1, 2]. Predictability reflects the reliability of cue–outcome associations, whereas controllability reflects the extent to which behaviour can influence aversive outcomes. Both may be particularly relevant to posttraumatic stress disorder (PTSD), which is associated with altered aversive learning and threat-related behavioural and physiological responses [3, 4]. Individuals with PTSD show reduced physiological discrimination between danger and safety cues and broader generalisation of conditioned fear to safe cues resembling learned danger signals [5, 6]. How PTSD affects learning and stress responses when threat predictability and controllability vary remains unclear.

Predictability allows individuals to learn how reliably cues signal aversive outcomes and revise expectations when contingencies change. Greater PTSD symptom severity is associated with difficulty learning that previously threatening cues no longer predict aversive outcomes [7], while intolerance of uncertainty is associated with more severe posttraumatic stress symptoms [8]. Experimental evidence indicates differences across response measures. Startle responses to predictable threat appear comparable across PTSD, generalised anxiety disorder and healthy groups, whereas heightened anxiety during unpredictable threat seems specific to PTSD [9]. Both soldiers with PTSD and deployment-exposed controls showed greater threat expectancy and lower skin conductance responses to predictable than unpredictable threat. However, soldiers with PTSD exhibited lower skin conductance overall and different neural responses to predictability [10]. These findings suggest that PTSD may alter how predictive information shapes threat responses across subjective, physiological and neural measures.

Controllability is considered an important feature of traumatic experiences [11]. Individuals with elevated PTSD symptoms show greater subsequent avoidance when aversive stimuli are perceived as uncontrollable [12–14]. However, these findings do not establish how control shapes learning and stress responses during ongoing aversive exposure. Physiological responses also vary in PTSD. During aversive imagery, participants who had experienced one traumatic event showed stronger autonomic responses than those who had experienced multiple traumatic events [4]. Whether controllability similarly shapes behavioural and physiological responses in PTSD therefore remains unresolved.

Despite the relevance of both dimensions to PTSD, prior research has typically examined threat predictability and controllability in separate paradigms. Consequently, it remains unclear how individuals with PTSD learn when both predictive information and behavioural control vary within the same context. Examining behavioural and physiological responses within the same task can determine whether predictability and controllability have similar or distinct effects across these response systems.

To characterize the learning processes underlying responses to predictability and controllability, the Volatile Kalman Filter (VKF) models how beliefs about cue–outcome relationships are updated in changing environments [15]. It estimates trial-wise surprise (the discrepancy between expected and observed outcomes), belief uncertainty (uncertainty about the estimated probability of an outcome), and volatility (the extent to which the participant expects cue–outcome relationships to change over time). These estimates characterise belief updating and may help explain stress responses. de Berker, Rutledge [16] found that greater subjective uncertainty about whether an electric shock would occur, inferred from participants’ predictions using a computational learning model, was associated with higher subjective stress and skin conductance. Previous reinforcement-learning studies in PTSD reported greater adjustment of attention following unexpected negative outcomes [17] and reduced neural encoding of positive prediction errors during monetary reward learning [18], despite no group differences in learning rates (the extent to which beliefs are updated in response to new observations) in either study. However, these models do not separately quantify surprise, belief uncertainty and volatility. Distinguishing these quantities enables examination of how computational learning estimates relate to task performance, subjective stress and autonomic responding in PTSD.

To address these questions, we examined whether PTSD is associated with reduced sensitivity to threat predictability and controllability during aversive learning. PTSD and healthy participants completed highly predictable, moderately predictable and unpredictable blocks under controllable and uncontrollable conditions. Correct predictions reduced shock intensity under the controllable condition, whereas shock intensity was independent of accuracy under the uncontrollable condition. We measured prediction accuracy, reaction time, subjective stress and anticipatory skin conductance. The Volatile Kalman Filter estimated surprise, belief uncertainty, volatility and learning rate [15]. We hypothesised reduced behavioural and physiological differentiation across blocks and conditions in PTSD. We further hypothesised that the relationships between model-derived learning estimates and behavioural and physiological responses would differ between groups. Limited evidence in prior studies precluded predictions about the direction of these differences.

## Methods

### Participants

Fifty-nine adults aged 18 to 40 years were recruited, comprising 30 healthy non-trauma exposed controls and 29 participants with probable PTSD. PTSD symptoms were assessed using the Posttraumatic Stress Disorder Checklist for DSM-5 (PCL-5), with a score of 33 or higher required for inclusion in the PTSD group, consistent with probable PTSD [19]. The PTSD group therefore comprised individuals with probable PTSD based on self-reported symptoms rather than a clinical diagnosis established through a structured diagnostic interview. Lifetime trauma exposure was assessed using the Life Events Checklist for DSM-5 to confirm traumatic-event exposure [20]. Exclusion criteria for both groups included current suicidality, neurological or cardiovascular disorders, current smoking, substance use, and medication use. Participants in the PTSD group were also excluded if they met criteria for other psychiatric disorders (as determined by self-report). All participants provided written informed consent and received monetary compensation. The study was approved by the Human Research Ethics Committee of the University of Melbourne (reference number: 2025-31388-64207-4). Questionnaire and screening procedures are described in the Supplemental information.

### Task and Experimental Design

The probabilistic aversive-learning paradigm has been described in detail in a previous publication [21] and is summarized here. Full procedural details can be found in the supplementary materials. Participants completed a controllable and an uncontrollable session, each comprising 320 trials. On each trial, one of two visual cues was presented and participants predicted whether a snake outcome would occur. Snake outcomes were paired with electric shock. In the controllable condition, correct prediction of a snake outcome resulted in a low-intensity shock, whereas an incorrect prediction resulted in a high-intensity shock. In the uncontrollable condition, shock intensity was independent of prediction accuracy. The uncontrollable session was completed second and replayed the participant-specific shock-intensity sequence from the controllable session, thereby equating shock exposure across sessions.

Predictability varied across 10 unsignalled blocks. The two cues predicted snake outcomes with probabilities of 90% and 10% in highly predictable blocks, 70% and 30% in moderately predictable blocks, and 50% in unpredictable blocks. Participants were informed that cue-outcome contingencies could change but were not signaled when transitions occurred. Full details of trial timing, shock calibration, and stimulus delivery are provided in the Supplemental information.

### Behavioral Measures, Subjective Stress Ratings, and Physiological Measures

Prediction accuracy was defined as the proportion of trials on which participants correctly predicted the outcome, calculated separately for each condition. Reaction time was defined as the interval from cue onset to response. Participants assessed their subjective stress level on a five-point scale from 0 (not stressed) to 4 (high stress) every four to six trials. Electrodermal activity was recorded continuously, and anticipatory skin conductance responses (SCRs) were quantified as the peak phasic response within the 2-second interval preceding outcome presentation. Full details of physiological acquisition, preprocessing, artifact rejection, and exclusion criteria are provided in the Supplement.

### Bayesian Learning Modeling and General Linear Model-Based Analyses

Trial-by-trial belief updating was modeled using the Volatile Kalman Filter (VKF), following the formulation described in [21] and [15]. The VKF was fitted separately for each participant and condition to derive trial-wise estimates of surprise, belief uncertainty, volatility, and learning rate.

To determine how these computational quantities relate to subjective, behavioral, and physiological responses, participant-level general linear models were fitted separately for each response measure (subjective stress ratings, reaction times, and skin conductance responses), group, and controllability condition. Surprise, belief uncertainty, and volatility were entered into a general linear model separately. Prediction accuracy was included as a covariate in all models, with the preceding stress rating additionally included for subjective ratings. The computational regressor and covariates were z-standardised within each participant and controllability condition before model fitting to place them on a common scale. Random-effects Bayesian model selection using the Bayesian Information Criterion (BIC) was conducted to to identify the model providing the strongest account of each response measure [22, 23]. Participant-level regression coefficients were subsequently compared across groups and controllability conditions. Additional analyses examined associations between learning parameters, behavioural performance and questionnaire scores, and correlations between regression coefficients (β) for the same computational predictor across response measures. Full details of the VKF, linear model specification and parameterisation, and additional analyses are provided in the Supplement.

### Statistical Analysis

A 2 × 2 × 3 mixed-design analyses of variance, with Group (healthy, PTSD) as a between-participant factor and Controllability (controllable, uncontrollable) and Predictability (highly predictable, moderately predictable, unpredictable) as within-participant factors was used to compare prediction accuracy, reaction time, and anticipatory skin conductance responses separately. Significant effects were followed by Bonferroni-corrected comparisons. Detailed statistical procedures are provided in the Supplemental information.

## Results

### Participant characteristics

Demographic characteristics and psychometric measures for both groups are summarised in Table 1. The groups did not differ significantly in gender distribution. Participants with PTSD had a mean PCL-5 score of 45.03 (SD = 11.26, range: 31–73) and scored significantly higher on measures of anxiety (Beck Anxiety Inventory; BAI), depression (Beck Depression Inventory; BDI) and both factors of intolerance of uncertainty (Intolerance of Uncertainty Scale; IUS-F1 and IUS-F2) than healthy participants (all p < 0.001).

**Table 1.** Demographic characteristics and psychometric measures of the healthy and PTSD groups.

| **Characteristic** | **Healthy (*n* = 30)** | **PTSD (*n* = 29)** | ***p*-value** |
|---|---|---|---|
| **Demographic characteristics** |  |  |  |
| Age (years) | 18 to 40 years | 18 to 40 years |  |
| Gender, *n* (%) |  |  | *p* > 0.05 |
| Female | 16 (53.3) | 16 (55.2) |  |
| Male | 14 (46.7) | 13 (44.8) |  |
| **Psychometric Measures** |  |  |  |
| PCL-5 |  | 45.03 (11.26) |  |
| BAI | 9.37 (8.15) | 41.38 (10.16) | p < 0.001 |
| BDI | 6.03 (6.27) | 39.21 (10.59) | p < 0.001 |
| IUS-F1 | 28.57 (10.90) | 52.14 (13.11) | p < 0.001 |
| IUS-F2 | 26.13 (9.58) | 43.00 (9.17) | p < 0.001 |

### Prediction accuracy is lower in PTSD under high predictability

Prediction accuracy declined with decreasing predictability across groups, *F*(2,108) = 185.93, *p*< 0.001, and was lower overall in participants with PTSD relative to healthy controls, *F*(1,54) = 14.69, *p* < 0.001 (Figure. 2). A significant Group × Predictability interaction, *F*(2,108) = 4.40, *p* = 0.015, showed that group differences varied with predictability (Fig. 1). Follow-up comparisons showed lower accuracy in PTSD specifically under high predictability, in both controllable, *t*(51.74) = 3.31, corrected *p* = 0.010, and uncontrollable conditions, *t*(46.41) = 2.83, corrected *p* = 0.042. No group differences were observed at moderate or low predictability. Accuracy was lower in the controllable than uncontrollable condition across groups, *F*(1,54) = 18.93, *p* < 0.001, with no Group × Controllability interaction. Follow-up comparisons showed that this controllability difference was significant in healthy participants under moderate predictability, *t*(27) = −3.12, corrected *p* = 0.026, but was not significant in the PTSD group.

**Figure 1.**
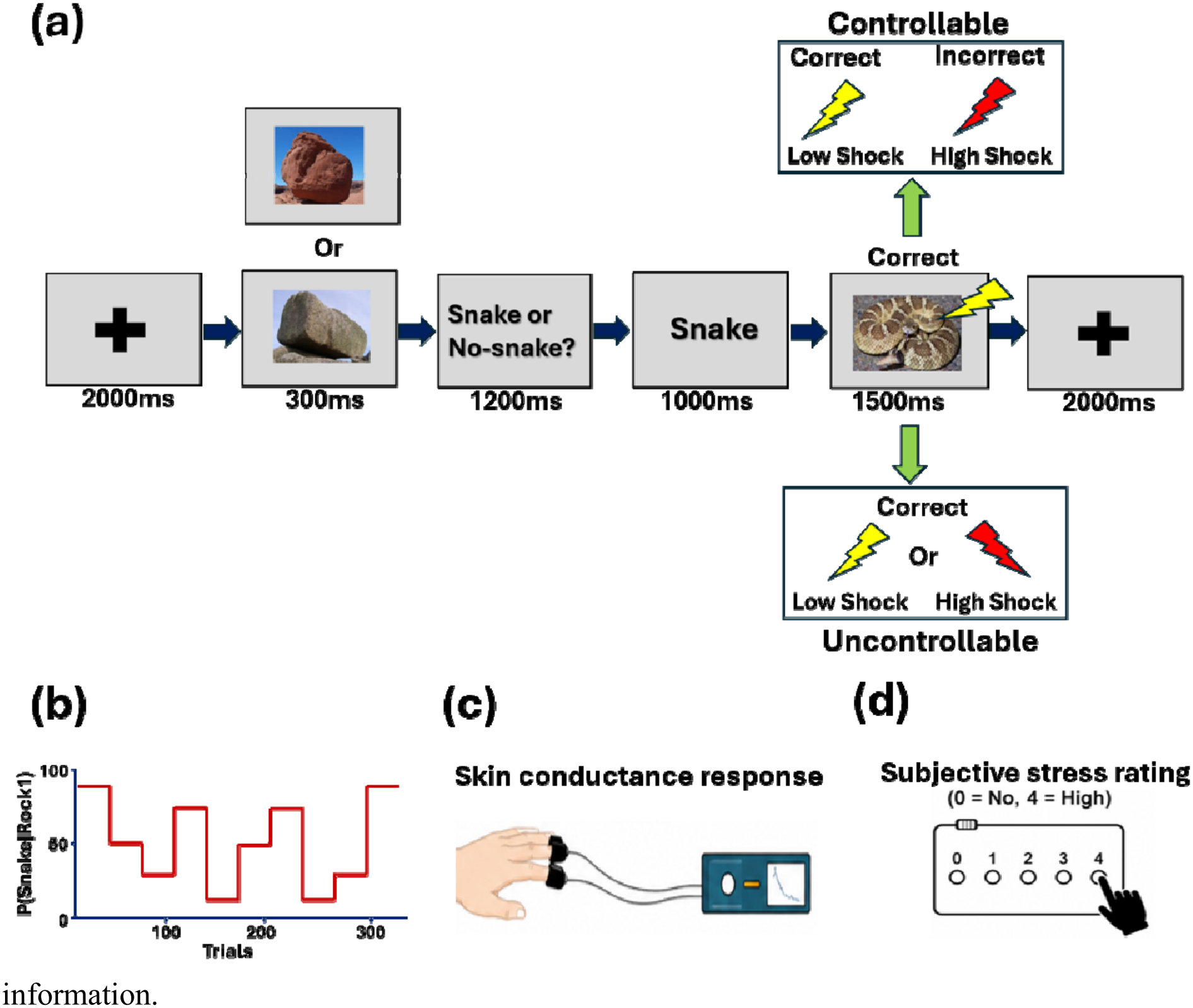
Schematic overview of the probabilistic aversive-learning task. Participants with PTSD and healthy participants completed controllable and uncontrollable threat conditions. (a) Each trial began with fixation, followed by one of two rock cues. Participants predicted whether a snake would appear and then received outcome feedback. Snake-present outcomes were accompanied by an electric shock. In the controllable condition, correct predictions reduced shock intensity, whereas incorrect predictions resulted in a high-intensity shock. In the uncontrollable condition, shock intensity was independent of prediction accuracy. Yellow and red lightning bolts represent lower- and higher-intensity shocks, respectively. (b) Cue–outcome probabilities varied across 10 unsignalled blocks, encompassing highly predictable, moderately predictable and unpredictable contingencies. (c) Skin conductance was recorded continuously using electrodes attached to the non-dominant hand. (d) Participants intermittently rated their subjective stress on a five-point scale ranging from 0 (no stress) to 4 (high stress).

**Figure 2.**
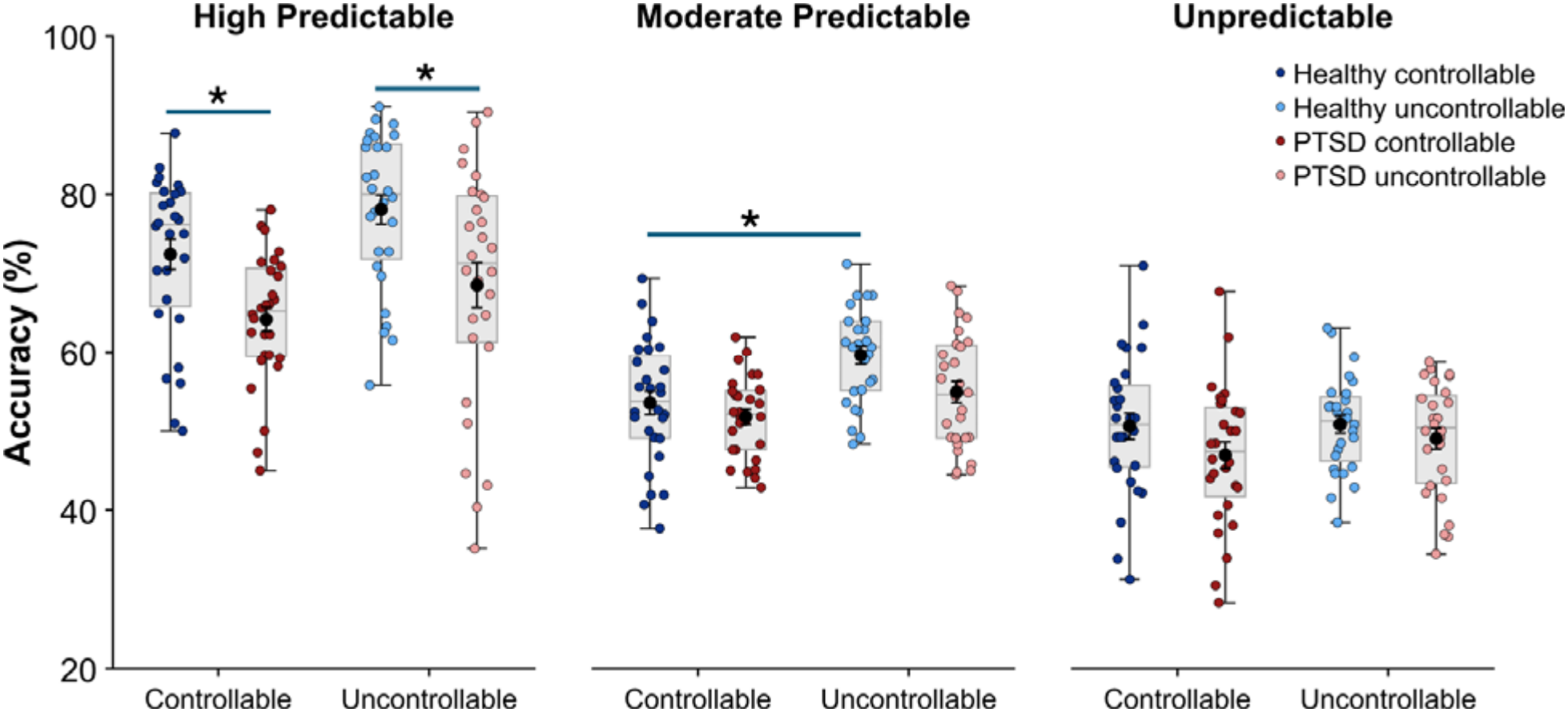
PTSD is associated with lower prediction accuracy under high predictability. Prediction accuracy (%) is shown for healthy participants (dark blue, controllable; light blue, uncontrollable) and participants with PTSD (dark red, controllable; light red, uncontrollable) across highly predictable, moderately predictable, and unpredictable blocks. In boxplots, individual points represent participants, and black circles indicate group means. Participants with PTSD showed lower prediction accuracy than healthy participants specifically under high predictability, in both the controllable (corrected p = 0.010) and uncontrollable (corrected p = 0.042) conditions, with no group differences under moderate predictability or unpredictability. Across groups, accuracy was lower in the controllable than uncontrollable condition. Within healthy participants, this controllability difference was significant under moderate predictability (corrected p = 0.026), whereas no significant controllability differences were observed in the PTSD group. The Group × Predictability interaction was significant, F(2,108) = 4.40, p = 0.015. Prediction accuracy decreased as predictability decreased across both groups F(2, 108) = 185.93, p < 0.001.

### PTSD is associated with slower reaction times and reduced modulation by controllability

Reaction times were longer overall in participants with PTSD than in healthy participants, F(1,54) = 206.88, p < 0.001 (Fig. 3). Reaction times also differed across predictability levels, F(2,108) = 5.91, p = 0.004, with the longest mean reaction times under high predictability, averaged across groups and controllability conditions. A significant Group × Controllability interaction, F(1,54) = 6.90, p = 0.011, indicated that the effect of controllability differed between groups. Follow-up comparisons showed slower responses in the controllable than uncontrollable condition in healthy participants under high predictability (corrected p < 0.001), whereas no significant controllability differences were observed in participants with PTSD. The Group × Controllability × Predictability interaction was not significant, F(2,108) = 0.35, p > 0.05.

**Figure. 3.**
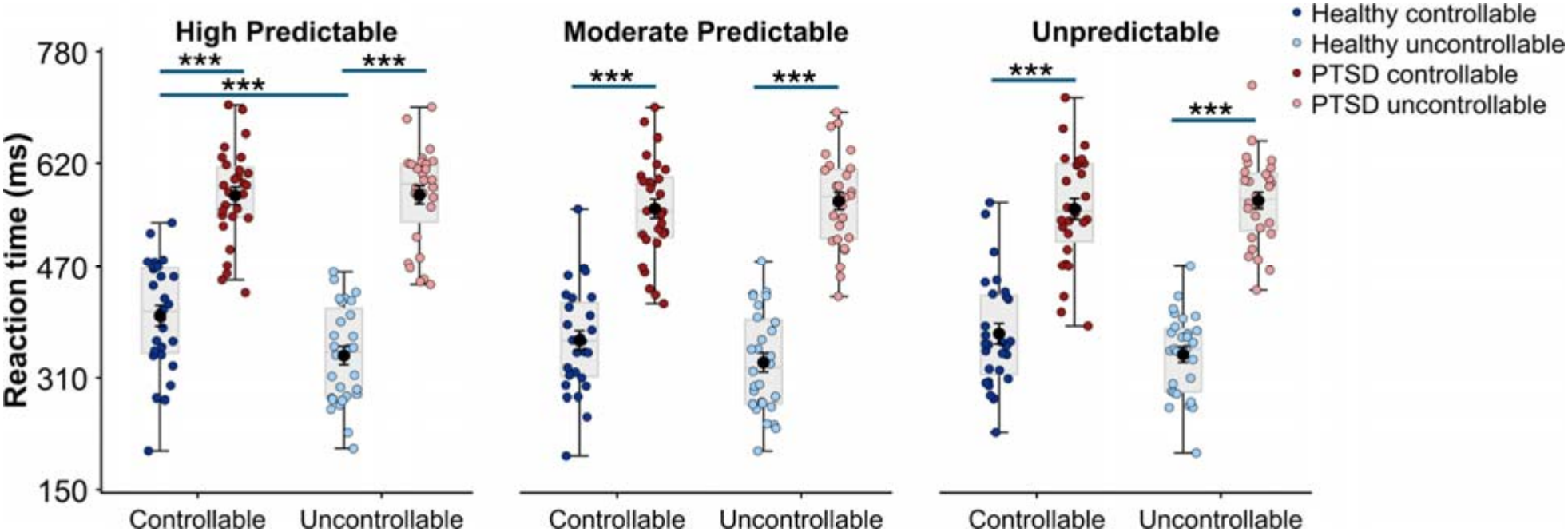
Participants with PTSD exhibited prolonged reaction times and no controllability-related differences. Reaction times (ms) across controllable and uncontrollable aversive learning conditions in healthy participants and participants with PTSD under highly predictable, moderately predictable and unpredictable blocks. Boxplots indicate the median and interquartile range, black circles indicate group means, and individual data points represent single participants. Participants with PTSD exhibited substantially longer reaction times than healthy participants across all controllability and predictability conditions, reflected in a significant main effect of Group, F(1,54) = 206.88, p <0.001. In healthy participants, reaction times were longer during highly predictable controllable relative to uncontrollable conditions, whereas no significant controllability effects were observed during moderately predictable or unpredictable conditions. In contrast, participants with PTSD showed no significant modulation of reaction times by controllability at any predictability level. The significant Group × Controllability interaction, F(1,54) = 6.90, p = 0.011, indicated that the effect of controllability on reaction times differed between groups.

### Elevated skin conductance and reduced modulation by predictability and controllability in PTSD

Anticipatory SCRs were greater overall in participants with PTSD than in healthy participants, *F*(1,52) = 307.39, *p* < 0.001 (Fig. 4). Significant Group × Controllability, *F*(1,52) = 87.73, *p* < 0.001, Group × Predictability, *F*(2,104) = 101.59, *p* < 0.001, and Group × Controllability × Predictability interactions, *F*(2,104) = 95.11, *p* < 0.001, showed that the effects of predictability and controllability on SCRs differed between groups. Participants with PTSD showed consistently elevated SCRs with no significant modulation by either predictability or controllability, whereas healthy participants showed clear modulation by both factors. In participants with PTSD, SCRs did not differ between controllability conditions at any predictability level or across predictability levels within either controllability condition (all corrected *p* > 0.05). In healthy participants, SCRs were greater in the controllable than uncontrollable condition under high predictability, *t*(26) = 13.28, *p* < 0.001, but greater in the uncontrollable than controllable condition in unpredictable blocks, *t*(26) = 2.78, *p* = 0.030, with no difference under moderate predictability. Within the controllable condition, SCRs were greater during unpredictable than highly and moderately predictable blocks, whereas within the uncontrollable condition, SCRs were lower during highly predictable than moderately predictable and unpredictable blocks.

**Figure 4.**
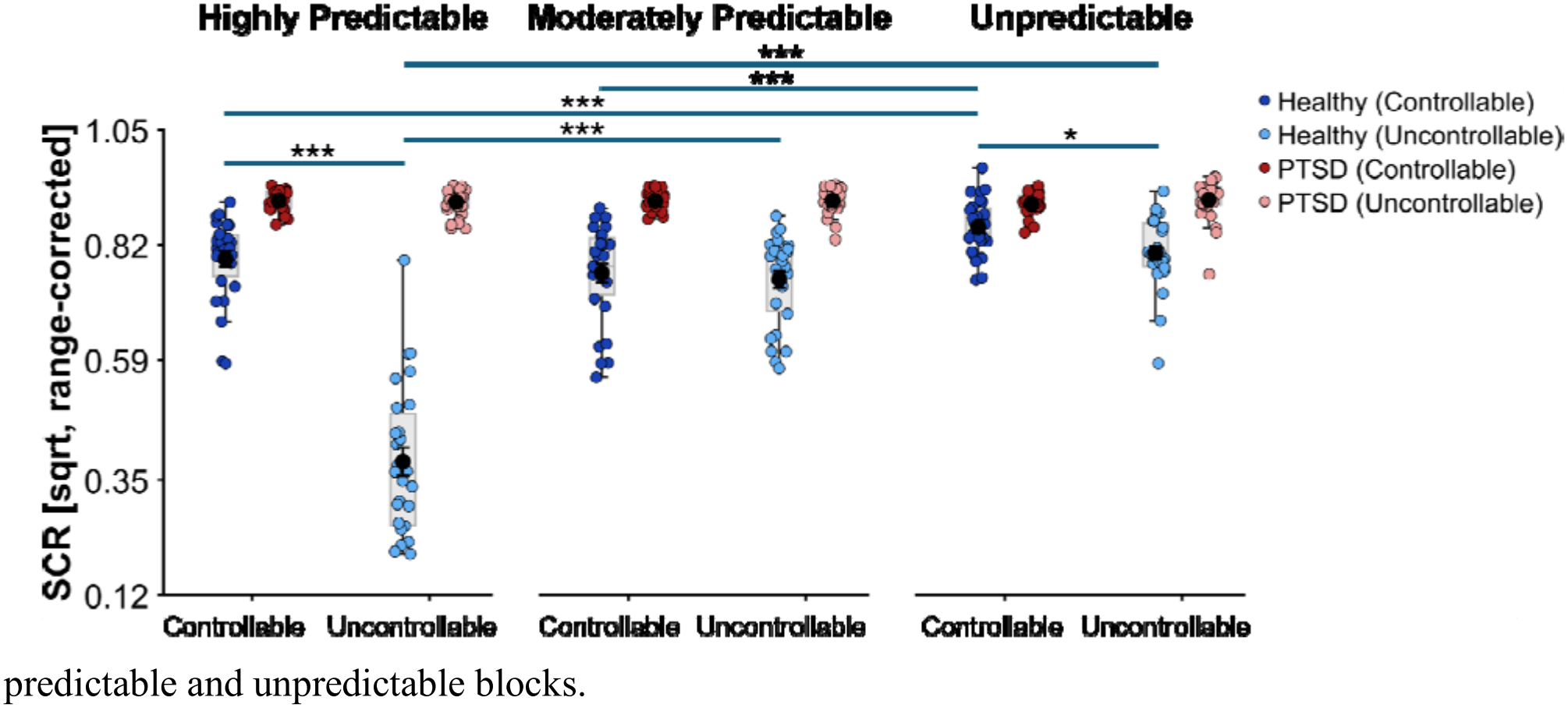
PTSD is associated with elevated and less differentiated anticipatory SCRs. Anticipatory SCRs are shown across controllable and uncontrollable conditions at each level of predictability for participants with PTSD and healthy participants. Dark red and light red indicate controllable and uncontrollable conditions, respectively, in participants with PTSD, whereas dark blue and light blue indicate the corresponding conditions in healthy participants. Boxplots show the distribution of participant values, with black circles indicating group means and individual points representing participants. Participants with PTSD showed markedly higher SCRs than healthy participants across predictability and controllability conditions, reflected in a significant main effect of Group, F(1,52) = 307.39, p < 0.001. SCRs in participants with PTSD did not differ significantly between controllability conditions or across predictability levels. In contrast, healthy participants showed clear modulation of SCRs by both controllability and predictability, with higher responses during highly predictable blocks in the controllable condition and during unpredictable blocks in the uncontrollable condition. These group differences were reflected in significant Group × Controllability, F(1,52) = 87.73, p < 0.001, Group × Predictability, F(2,104) = 101.59, p < 0.001, and Group × Controllability × Predictability interactions, F(2,104) = 95.11, p < 0.001.

### Belief uncertainty best explains PTSD reaction times across conditions, while rating and SCR predictors vary by group and controllability

Bayesian model comparison showed that the computational quantity that best explained each response differed by group and controllability (Fig. 5). For subjective ratings, belief uncertainty best explained responses in PTSD under controllable conditions, whereas volatility best explained responses in healthy participants. Under uncontrollable conditions, this pattern reversed, with volatility best explaining ratings in PTSD and belief uncertainty in healthy participants. For reaction times, belief uncertainty best explained responses in PTSD under both controllability conditions and in healthy participants under controllable conditions, whereas no model clearly predominated in healthy participants under uncontrollable conditions. For SCRs, volatility best explained responses in PTSD under controllable conditions, whereas belief uncertainty best explained responses in healthy participants. Under uncontrollable conditions, no model clearly predominated in PTSD, whereas volatility best explained SCRs in healthy participants.

**Figure. 5.**
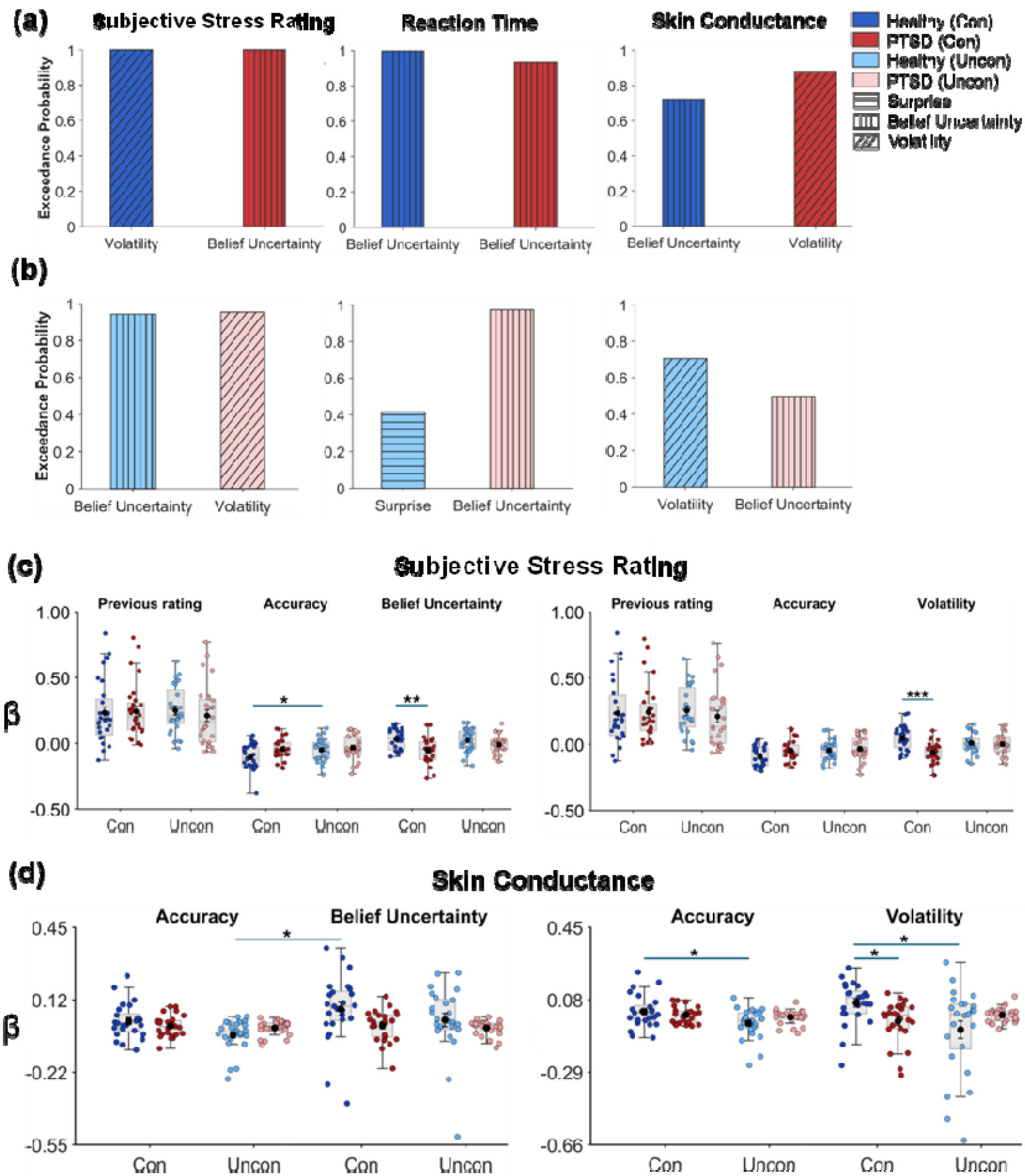
Distinct computational quantities underlie subjective, behavioural and physiological responses across groups and controllability conditions. **(a,b)**, Exceedance probabilities from Bayesian model comparison for surprise, belief uncertainty, and volatility models of subjective stress ratings, reaction times, and anticipatory skin conductance responses in healthy participants and participants with PTSD under controllable (a) and uncontrollable (b) conditions. Under controllable conditions, subjective ratings were best explained by volatility in healthy participants and belief uncertainty in PTSD, whereas anticipatory skin conductance responses showed the opposite pattern. Belief uncertainty best explained reaction times in both groups. Under the uncontrollable condition, subjective ratings were best explained by volatility in PTSD and belief uncertainty in healthy participants, whereas volatility best explained reaction times and skin conductance responses in healthy participants.(c,d) Participant-level regression coefficients for subjective stress ratings (c) and anticipatory skin conductance responses (d). Under controllable conditions, participants with PTSD showed smaller belief-uncertainty and volatility coefficients for subjective ratings and larger volatility coefficients for skin conductance responses than healthy participants. No significant group differences were observed under uncontrollable conditions.

Following model comparison, participant-level regression coefficients were compared to determine whether the association between each computational quantity and the corresponding response differed between PTSD and healthy participants within each controllability condition (Fig. 5c–d). Significant group differences were observed only for subjective ratings and SCRs under controllable conditions. For subjective ratings, participants with PTSD had smaller belief-uncertainty coefficients, *t*(51.59) = 3.77, corrected *p* = 0.003, and smaller volatility coefficients, *t*(51.42) = 4.72, corrected *p* < 0.001, than healthy participants. For SCRs, participants with PTSD had larger volatility coefficients than healthy participants under the controllable condition, *t*(23.68) = 3.04, corrected *p* = 0.014. The group difference in SCR belief-uncertainty coefficients did not remain significant after correction (corrected *p* > 0.05). Reaction-time coefficients did not differ between groups under either controllability condition (Supplementary Fig. 1), and no significant group differences in subjective-rating or SCR coefficients were observed under uncontrollable conditions. We also examined whether individual differences in the association of each computational quantity with subjective stress ratings were related to its association with SCRs by correlating the corresponding regression coefficients across participants. No correlations survived Bonferroni correction in either group under either controllability condition (Supplementary Fig. S2).

### Model-derived learning measures predict behavioral performance in healthy control but not in PTSD

We next asked whether learning dynamics were reflected in behavioural performance by relating learning rate and volatility update rate to prediction accuracy and reaction time. Learning rate reflects how strongly new outcomes update current beliefs. In PTSD, learning rate was not significantly associated with accuracy. In healthy participants, higher learning rates were associated with lower accuracy in highly predictable blocks under both controllable (*r* = −0.63, corrected *p* = 0.004) and uncontrollable conditions (*r* = −0.68, corrected *p* < 0.001; Fig. 6), linking stronger updating to poorer performance when cues were reliable. A similar association in moderately predictable blocks under the uncontrollable condition did not survive Bonferroni correction (*r* = −0.47, raw *p* = 0.011, corrected *p* = 0.128). The positive association between volatility update rate and accuracy in healthy participants during moderately predictable blocks under the controllable condition also did not survive correction (*r* = 0.38, raw *p* = 0.042, corrected *p* = 0.504). In unpredictable blocks under the uncontrollable condition, higher learning rates correlated with slower responses in healthy participants (*r* = 0.38, raw *p* = 0.040, corrected *p* = 0.481) and faster responses in PTSD (*r* = −0.41, raw *p* = 0.029, corrected *p* = 0.352). However, neither reaction-time association survived correction.

**Figure 6.**
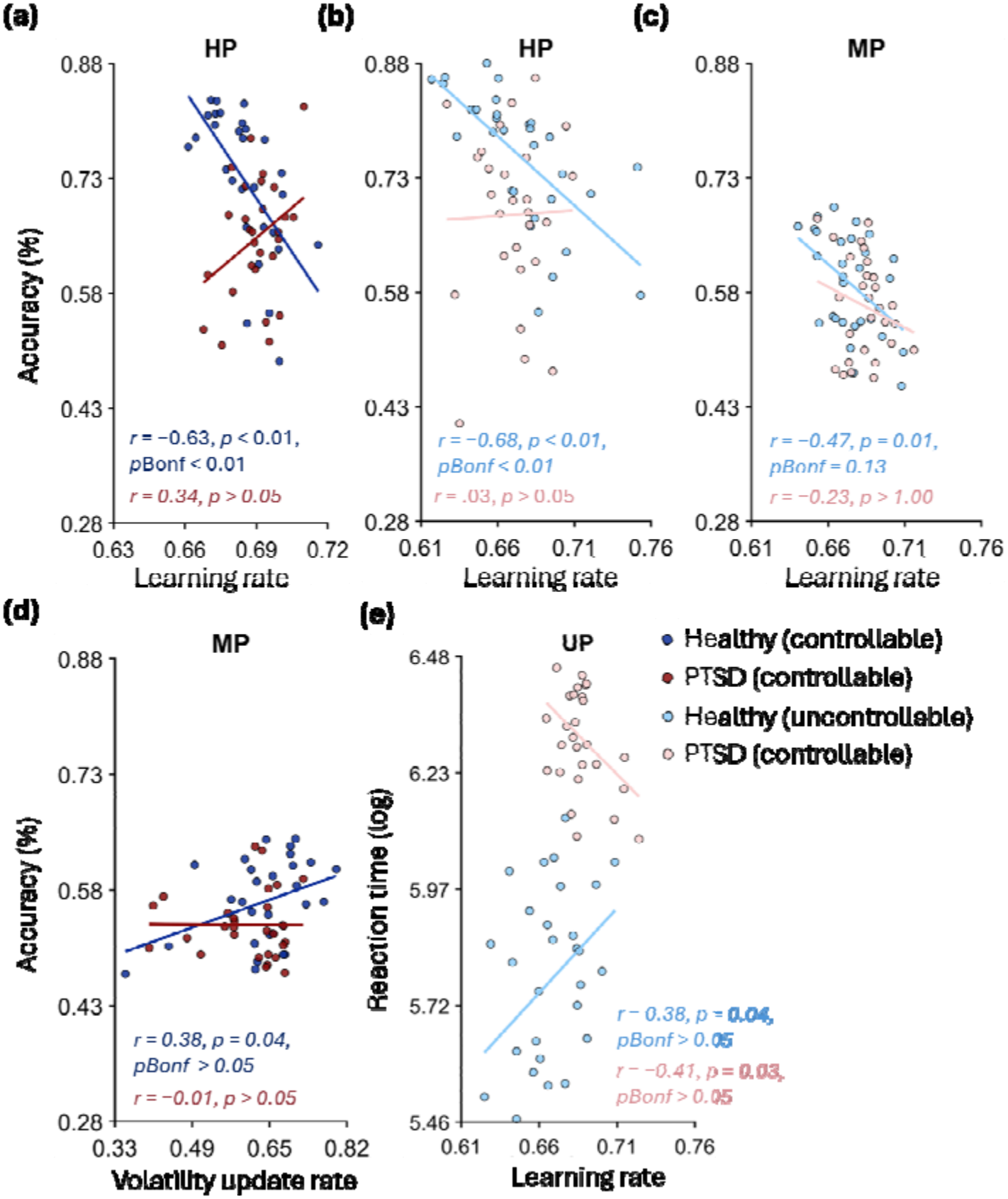
Associations between computational learning estimates and task performance in PTSD and healthy participants. Each point represents one participant, and solid lines show linear fits. Dark red and light red indicate participants with PTSD under controllable and uncontrollable conditions, respectively. Dark blue and light blue indicate healthy participants under the corresponding conditions. Values within each panel show Pearson’s r, raw p-values and Bonferroni-adjusted p-values. (a, b) Learning rate and prediction accuracy in highly predictable blocks under controllable (a) and uncontrollable (b) conditions. (c) Learning rate and prediction accuracy in moderately predictable blocks under the uncontrollable condition. (d) Volatility update rate and prediction accuracy in moderately predictable blocks under the controllable condition. (e) Learning rate and reaction time in unpredictable blocks under the uncontrollable condition. No displayed associations in PTSD survived Bonferroni correction. In healthy participants, higher learning rates were associated with lower accuracy in highly predictable blocks under both conditions (a, r = −0.63; b, r = −0.68), and both associations survived correction. HP, highly predictable; MP, moderately predictable; UP, unpredictable.

## Discussion

The present study examined behavioral and physiological responses during aversive learning in individuals with PTSD and healthy controls across varying levels of outcome predictability and controllability. Participants with PTSD showed reduced prediction accuracy specifically under highly predictable contingencies, generalized response slowing and elevated anticipatory SCRs that were weakly differentiated across conditions Computational findings suggested that subjective stress was best explained by belief uncertainty in PTSD and volatility in healthy participants under controllable condition, with the reverse pattern under uncontrollable condition. For SCRs, volatility best explained responses in PTSD and belief uncertainty in healthy participants under controllable condition. Under uncontrollable condition, volatility was favoured in healthy participants, while no model clearly predominated in PTSD. These findings suggested that PTSD is associated with reduced adaptation to environmental structure rather than a uniform deficit in aversive learning.

Prediction accuracy was selectively reduced in PTSD under highly predictable conditions, regardless of controllability, suggesting difficulty using reliable cue information to predict aversive outcomes. This interpretation is consistent with evidence of difficulties learning which cues predict shock in PTSD, with expectancy ratings indicating that the distinction between cues associated with shock and those presented without shock develops less readily than in trauma-exposed controls (Morey et al., 2020). Furthermore, individuals with PTSD show broader generalisation of shock expectancy to cues resembling a previously conditioned threat cue (Kaczkurkin et al., 2017), with elevated expectancies persisting despite repeated presentations without shock (Hammell et al., 2020). These findings suggest difficulty adjusting threat expectations according to the outcomes associated with individual cues. This difficulty may help explain the reduced accuracy in PTSD under highly predictable conditions, where cues provided the most reliable information about upcoming outcomes. Under highly predictable conditions, each cue reliably indicated which outcome was most likely to occur. The selective reduction in accuracy in PTSD suggests difficulty using this information to guide predictions. These findings extend research on threat expectancy generalisation by demonstrating reduced accuracy in predicting aversive outcomes even when the relationships between cues and outcomes are highly reliable.

PTSD was associated with generally slower responses, consistent with evidence of reduced processing speed and attention in PTSD [24, 25]. The prolonged reaction times observed here may reflect reduced attentional control rather than general motor slowing [26, 27]. More importantly, controllability modulated response speed in healthy participants but not in PTSD. Healthy participants showed slower responses when prediction accuracy influenced shock intensity, suggesting greater deliberation when their predictions could influence the aversive outcome. Related research highlights the relevance of both perceived and actual control to avoidance in PTSD. Avoidance may also be relevant to the slower reaction times observed in the PTSD group across both controllability conditions. Ueda, Lin [28] reported that greater avoidance symptom severity was associated with longer reaction times during a working memory task in women with PTSD, although this association did not survive correction for multiple comparisons. This finding raises the possibility that cognitive difficulties associated with avoidance may also contribute to slower responding during threat prediction in PTSD. Experimentally induced perceptions of uncontrollability increased subsequent avoidance in women with elevated PTSD symptoms (Hancock & Bryant, 2018), while the loss of actual control over aversive noise was also associated with greater subsequent avoidance in this population [12, 14].

Anticipatory SCRs were markedly and persistently elevated across conditions in PTSD. In contrast, SCRs in healthy controls changed according to how strongly cues predicted shock and whether accurate predictions could reduce shock intensity [16, 29]. The overall elevation in SCRs is consistent with the hyperarousal characteristic of PTSD [30]. The absence of significant SCR differences across predictability levels and controllability conditions further suggests that this heightened anticipatory arousal was less responsive to the reliability of cue information and whether accurate predictions reduced shock intensity.,. This pattern is consistent with evidence showing that physiological responses to threat in PTSD can persist despite an awareness of safety contingencies, i.e. less effectively inhibited by safety cues [6, 31], as well as evidence of persistent electrodermal responding during extinction in fear conditioning [32].

Computational modelling suggested that controllability shaped the explanation of behavioural responses differently in PTSD and healthy participants (Fig. 5a–b). When accurate predictions reduced shock intensity, belief uncertainty best explained subjective stress in PTSD, suggesting that confidence in predictions may be particularly relevant when accuracy determines the intensity received. Norbury et al. (2022) proposed that difficulty distinguishing which outcomes are associated with different stimuli could increase uncertainty about expected outcomes in PTSD. This provides a possible basis for understanding why belief uncertainty relates to stress when accurate predictions are necessary to reduce shock intensity. Without control, volatility better explained subjective stress in PTSD, suggesting that stress instead tracked inferred changes in outcome probabilities. Healthy participants showed the opposite pattern. These findings suggest that accounts emphasising difficulties tracking and updating outcome relationships in PTSD (Cisler et al., 2024) should consider whether predictions influence the aversive consequences experienced. This is consistent with evidence that perceived uncontrollability and feelings of helplessness during trauma are associated with an increased risk of persistent and more severe PTSD symptoms (Muskens et al., 2026). The behavioural relevance of control is further supported by increased avoidance following perceived lack of control and loss of actual control in women with elevated PTSD symptoms (Hancock & Bryant, 2018, 2020). Reaction times differed, with belief uncertainty providing the best explanation in PTSD across both controllability conditions. Greater PTSD symptom severity has been associated with slower responses during an attentional control task (White et al., 2015). More directly, Norbury et al. (2022) interpreted longer responses during aversive learning as reflecting uncertainty about stimulus and outcome relationships. Our findings suggest that the association between uncertainty and subjective stress in PTSD depends on controllability, whereas uncertainty remains relevant to response timing across conditions.

The computational modelling of SCRs suggested that controllability was relevant to how learning about aversive outcomes related to anticipatory arousal in PTSD (Fig. 5). When accurate predictions reduced shock intensity, volatility best explained SCRs in PTSD, while belief uncertainty best explained healthy participants’ responses. This suggests that inferred changes in outcome probabilities were particularly relevant to explaining autonomic responses in PTSD under controllable conditions. Such changes could be physiologically salient because they affect the reliability of predictions used to reduce shock intensity. Previous computational research supports examining autonomic responses in PTSD in relation to changing expectations. Letkiewicz et al. (2022) found that SCRs in women with PTSD were best explained by a model that inferred which cue and outcome relationships applied during learning. Homan et al. (2019) similarly associated greater PTSD symptom severity with greater physiological adjustment following unexpected aversive outcomes. The present findings suggest that behavioural control provides an important context for these learning-related physiological responses. When shock intensity was independent of prediction accuracy, no model clearly predominated in PTSD, whereas volatility best explained healthy participants’ SCRs. Thus, volatility did not provide a general explanation of autonomic responding in PTSD but was preferred specifically when accurate predictions could reduce the aversive consequences experienced.

Learning rates were associated with prediction accuracy in healthy participants but not reliably in PTSD. In the present task, accurate prediction required learning the outcome probabilities associated with each cue and adjusting expectations when these probabilities changed between blocks. The absence of reliable associations in PTSD raises the possibility that the rate of updating alone did not adequately capture how outcome information supported prediction. Norbury et al. (2022) proposed that difficulties distinguishing stimulus and outcome relationships could increase uncertainty about expected outcomes in PTSD. Such difficulties could limit prediction accuracy even when expectations are updated. Cisler et al. (2024) similarly emphasised the importance of identifying which outcome relationships currently apply and recognising when they change [3]. Neural evidence suggests that differences in processing new information may not be reflected in estimated learning rates. Ross et al. (2018) found reduced neural encoding of positive reward prediction errors in women with PTSD during reward learning, indicating weaker neural responses when rewards exceeded expectations, despite similar learning parameters and task performance across groups [18]. Together, these findings suggest that interpreting prediction accuracy in PTSD requires considering both how strongly new outcomes influence expectations and how accurately cue and outcome relationships are distinguished. The weaker evidence for associations between belief updating and behavioral performance in PTSD (Supplementary Tables 1–3), together with limited evidence for associations between subjective and autonomic representations of belief uncertainty, suggests that learning-related computations may relate differently to individual response systems.

A limitation in this study is that session order was fixed, with the uncontrollable session always following the controllable condition. This was necessary to ensure the shock sequence in the uncontrollable condition was generated from each participant’s preceding controllable-condition performance, thereby preserving participant-specific matching of shock exposure across conditions. Although this design does not allow session-order effects to be completely separated from controllability, the main PTSD findings were not characterised by uniform improvement in uncontrollable condition, making a simple practice or familiarity account unlikely. Nonetheless, potential order effects should be considered when interpreting differences between controllability conditions.

In conclusion, the present study shows that PTSD alters how predictability and controllability shape aversive learning across behavioral and autonomic systems. Rather than reflecting a generalized learning deficit, PTSD was associated with poorer use of highly predictable cue–outcome contingencies, reduced behavioral adjustment to controllability and autonomic adjustment to both predictability and controllability, and altered expression of computational uncertainty. These computational findings further suggest that the relationship between belief updating, and behavioral performance may differ in PTSD. These findings provide a mechanistic account of how PTSD alters learning when aversive outcomes differ in both their predictability and the extent to which they can be influenced by behavior.

## Data and Code Availability

The anonymised data supporting the findings are available on Figshare [33]. Analysis code for data processing, statistical analysis, and figure generation is available at [https://github.com/daniyalrajput/PTSD-predictability-controllability-aversive-learning_codes.git]. Computational modelling code is available at https://github.com/daniyalrajput/stress_study_KF_VKF_scripts.git

## Acknowledgments

We thank Andrea Putica for helpful suggestions regarding participant recruitment and all participants for their time and contribution to the study. We also thank Amy Neilson and Joshua Lynskey for making themselves available to provide clinical support if needed during data collection. We thank members of the Cognitive Neuroscience and Computational Psychiatry Lab and the Trauma, Anxiety and Stress Lab for their support and valuable discussions throughout the study. This project was funded by the 2023 Melbourne School of Psychological Sciences Research Incentive Scheme. Daniyal Rajput was supported by an Australian Government Research Training Program Scholarship.

