## Supplementary File for "Posttraumatic stress disorder is associated with reduced behavioural and physiological adaptation to changes in threat controllability and predictability"

### Supplemental Method

#### Participants and Screening

The PCL-5 comprises 20 self-report items assessing PTSD symptom severity. Each item is scored from 0 to 4, yielding a total score ranging from 0 to 80. Healthy comparison participants were required to report no history of psychiatric disorder.

#### Questionnaire Measures

Before the first experimental session, participants completed the Beck Depression Inventory (BDI), the Beck Anxiety Inventory (BAI), and the Intolerance of Uncertainty Scale (IUS). The IUS was separated into prospective intolerance of uncertainty, reflecting desire for predictability and certainty seeking, and inhibitory intolerance of uncertainty, reflecting difficulty thinking or acting under uncertainty. Questionnaire scores were used in group comparisons and secondary association analyses.

#### Task and Experimental Design

Participants received written task instructions and completed a brief practice session before the experimental task. Each participant then completed two 320-trial sessions, a controllable session followed by an uncontrollable session. On each trial, one of two rock-image cues was presented for 300 ms (±50 ms). Participants predicted whether a snake outcome would occur by pressing the left or right arrow key within a 1200-ms response window (±200 ms). The selected prediction remained visible for 1000 ms (±200 ms), followed by the outcome for 1500 ms (±200 ms). Snake-present outcomes were paired with either a low- or high-intensity electric shock. Each trial ended with a 2000-ms fixation interval.

#### Shock Calibration and Stimulation

Electrical stimulation was delivered using a Stimulus Isolator controlled through customized LabChart software via a PowerLab interface (ADInstruments, Dunedin, New Zealand). Stimulation was administered through an electrode positioned adjacent to the first dorsal interosseous muscle of the left hand. Shock intensity was calibrated before each session using a staircase procedure adapted from Gracely et al. (1988) [1]. Stimulation increased gradually between 0.1 and 8 mA, and participants rated each stimulation on a four-point scale from 1 (low) to 4 (painful). The intensity at the boundary between uncomfortable and painful ratings was used as the high-intensity shock. The low-intensity shock was set at 40% of the high-intensity value.

#### Subjective Stress and Electrodermal Recording

Participants provided 65 subjective stress ratings per session in response to the question, “How stressed do you feel at this moment?” Electrodermal activity was recorded continuously at 1000 Hz from the nondominant hand using two Ag/AgCl electrodes attached to the intermediate phalanges of the index and middle fingers. Signals were acquired using an FE116 GSR Amp connected to a PowerLab interface and recorded in LabChart software.

#### Skin Conductance Preprocessing

Skin conductance data were exported to MATLAB R2021b and preprocessed using PsychoPhysiological Modelling toolbox [version 5.0, [2]] together with custom MATLAB scripts. Data-quality checks identified signal dropout, unstable baselines, excessive noise, and movement-related artifacts. Movement artifacts were identified from rapid changes in the second derivative of the signal. Samples exceeding three standard deviations from the participant-specific mean were inspected and replaced by linear interpolation when confirmed as artifactual. Trials containing substantial artifacts or missing data were excluded, and participants with excessive invalid data were excluded from electrodermal analyses.

Following artifact correction, retained signals were band-pass filtered using a first-order Butterworth filter from 0.05 to 5 Hz and square-root transformed to reduce positive skew. Responses were range-corrected separately within participants and conditions to account for individual differences in skin conductance amplitude.

#### Behavioral Data Analysis

Accuracy and reaction time were calculated separately for highly predictable, moderately predictable, and unpredictable blocks within each controllability condition. Only valid trials were included in these calculations. Significant effects involving within-participant factors were followed by paired-samples tests, whereas significant group differences were examined using independent-samples tests. Bonferroni correction was applied to follow-up comparisons.

#### Computational Modeling of Learning

Computational modeling used the same Volatile Kalman Filter specification and fitting procedure as Study 1 [3]. The model was applied separately to the complete trial sequence from the controllable and uncontrollable sessions for each participant. Participant-level model inversion was performed using a Laplace approximation to the posterior implemented in the Computational and Biological Modelling toolbox. Two parameters were estimated for each participant and condition, including volatility update rate and learning rate. The fitted parameters were used to derive the trial-wise learning trajectories used in the subsequent model-based analyses. Full model equations and parameter definitions are provided in Study 1[3] and [4].

**Model-Based Analysis of Subjective, Behavioral, and Physiological Responses**

Participant-level models were estimated using ordinary least-squares regression in MATLAB. For each response measure ${(X}_{t})$ represented surprise, belief uncertainty, or volatility in separate models.

The subjective stress model was specified as:

Stressₜ = β₀ + β₁Xₜ + β₂Stressₜ₋₁ + β₃Accuracyₜ + εₜ

The reaction-time model was specified as:

RTₜ = β₀ + β₁Xₜ + β₂Accuracyₜ + εₜ

The anticipatory skin conductance model was specified as:

SCRₜ = β₀ + β₁Xₜ + β₂Accuracyₜ + εₜ

where Xₜ represented surprise, belief uncertainty, or volatility in separate models. β₀ denotes the intercept, β₁ represents the association between the computational predictor and the response measure, and εₜ denotes the residual error. All predictors were standardized within participant and session before model estimation. Models were fitted using ordinary least-squares regression in MATLAB.

**Bayesian Model Comparison**

For each participant and candidate model, Bayesian Information Criterion values were converted to approximate log model evidence and entered into random-effects Bayesian model comparison implemented in the VBA toolbox. The resulting exceedance probabilities were used to determine which of the three candidate models most strongly accounted for each response measure. Participant-level regression coefficients from the fitted models were retained for subsequent group-level analyses. The procedure followed the approach used in Study 1 [3].

**Group-Level Coefficient Analyses**

Participant-level regression coefficients were compared between healthy participants and participants with PTSD to determine whether associations between computational quantities and response measures differed between groups and controllability conditions. Coefficients were analyzed using mixed-design analyses including Group and Controllability, together with Predictor where applicable. Significant effects were followed by pairwise comparisons with correction for multiple comparisons.

**Associations Between Model-Derived Learning Measures and Behavior**

Mean trial-wise learning rate and participant-level volatility update rate and learning rate were correlated with prediction accuracy and reaction time. Pearson correlations were calculated separately for each participant group, controllability condition, and predictability level. These analyses examined whether individual differences in belief updating were associated with behavioral performance under different levels of predictability and controllability.

**Cross-Response and Questionnaire Analyses**

Cross-response analyses examined whether individual differences in associations with the same computational quantity were related across response domains. Participant-level regression coefficients from subjective stress models were correlated with corresponding coefficients from skin conductance and reaction-time models separately for each group and controllability condition.

Questionnaire analyses examined associations of BDI, BAI, and the two IUS factors with prediction accuracy, reaction time, skin conductance responses, mean learning rate, and volatility update rate. Pearson correlations were calculated separately for each group, controllability condition, and predictability level.

**Supplemental Results**

**Computational predictors of reaction time**

Regression coefficients for prediction accuracy, surprise, belief uncertainty, and volatility did not differ significantly between healthy participants and participants with PTSD under either controllability condition (Figure S1).

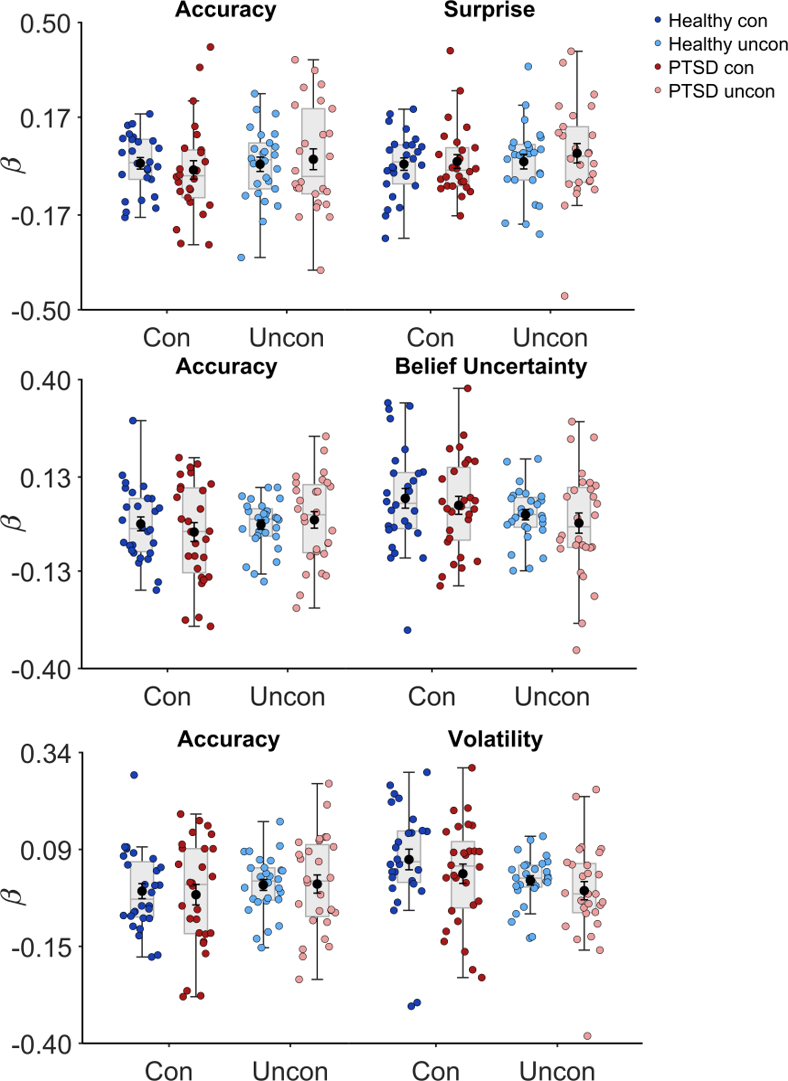

***Figure S1. Regression coefficients for reaction time across groups and controllability conditions.*** *Participant-specific regression coefficients (β) are shown for three competing models, each including prediction accuracy and one computational quantity: surprise (top), belief uncertainty (middle), or volatility (bottom). Individual dots represent participant-specific estimates. Dark blue and light blue represent healthy participants under controllable and uncontrollable conditions, respectively, whereas dark red and light red represent participants with PTSD under controllable and uncontrollable conditions, respectively. Con = controllable; Uncon = uncontrollable; PTSD = posttraumatic stress disorder.*

**Belief-uncertainty coefficients are inversely related across subjective and autonomic responses in PTSD**

Cross-response analyses examined whether participant-level regression coefficients for the same VKF-derived quantity were related across subjective and autonomic response domains (Fig. S2). In participants with PTSD, belief-uncertainty coefficients for subjective stress ratings were negatively correlated with corresponding SCR coefficients under uncontrollable conditions, *r* = −.410, raw *p* = .030. However, this association did not survive Bonferroni correction, corrected *p* > 0.05. The corresponding association was negligible in healthy participants, *r* = 0.041, raw *p* > 0.05, corrected *p* > 0.05. No cross-response associations remained significant after correction.

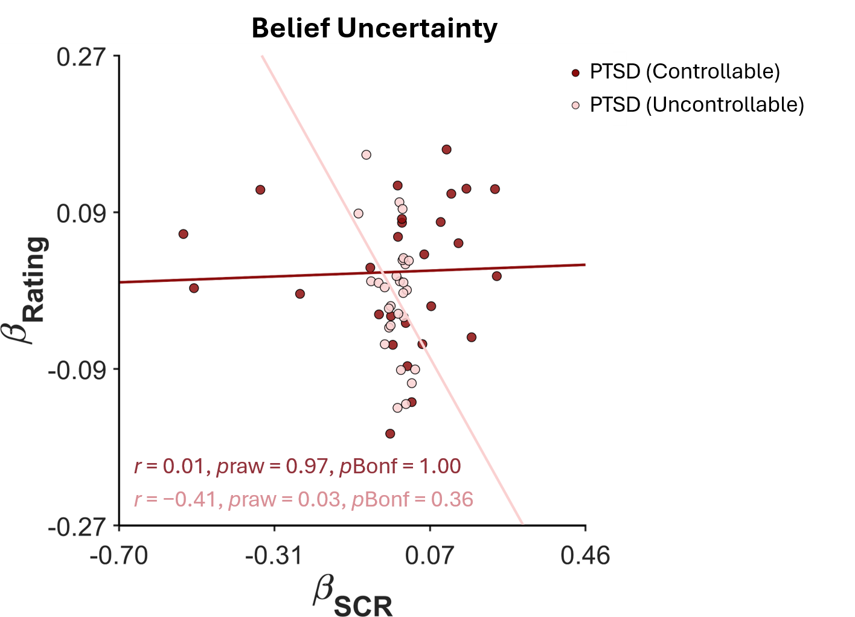

***Figure. S2 | Belief-uncertainty coefficients are inversely related across subjective rating and SCRs in PTSD under uncontrollable conditions****. Relationship between belief-uncertainty coefficients for subjective stress ratings (β Rating) and anticipatory skin conductance responses (β SCR) during the uncontrollable condition in healthy participants and participants with PTSD. Each point represents one participant. In participants with PTSD, greater belief-uncertainty sensitivity in subjective stress ratings was associated with lower belief-uncertainty sensitivity in anticipatory SCRs, r = −0.410, raw p = 0.030, corrected p > 0.05. No corresponding association was observed in healthy participants, r = 0.041, raw p >0.05, corrected p > 0.05.*

**Questionnaire associations with task measures were limited in PTSD**

Questionnaire analyses assessed whether individual differences in BAI, BDI and IUS measures were reflected in task performance and learning dynamics within each group. BAI, BDI and IUS scores were higher in participants with PTSD than healthy participants (all p < 0.001; Fig. S3). In PTSD, higher BDI scores correlated with lower learning rates in unpredictable blocks under the uncontrollable condition (r = −0.38, p = 0.047, pBonf = 0.569). Higher BDI and BAI scores also correlated with lower volatility update rates under this condition, however these did not survive correction for multiple comparisons (BDI: r = −0.42, p = 0.031, pBonf = 0.125; BAI: r = −0.44, p = 0.026, pBonf = 0.103). In healthy participants under the controllable condition, higher BDI scores correlated with higher learning rates in highly and moderately predictable blocks (r = 0.44 and 0.39, p = 0.020 and 0.041, pBonf = 0.245 and 0.492, respectively), and lower accuracy in these blocks (r = −0.42 and −0.47, p = 0.025 and 0.013, pBonf = 0.295 and 0.150, respectively). But again, these did not survival Bonferroni corrections. Higher BAI scores correlated with lower accuracy in moderately predictable blocks (r = −0.48, p = 0.010, pBonf = 0.122). Under the uncontrollable condition, healthy participants’ BDI scores correlated positively with learning rates in moderately predictable blocks (r = 0.48, p = 0.011, pBonf = 0.128). None of these correlations survived Bonferroni correction. IUS factor 1 and 2 scores showed no significant correlations in either group.

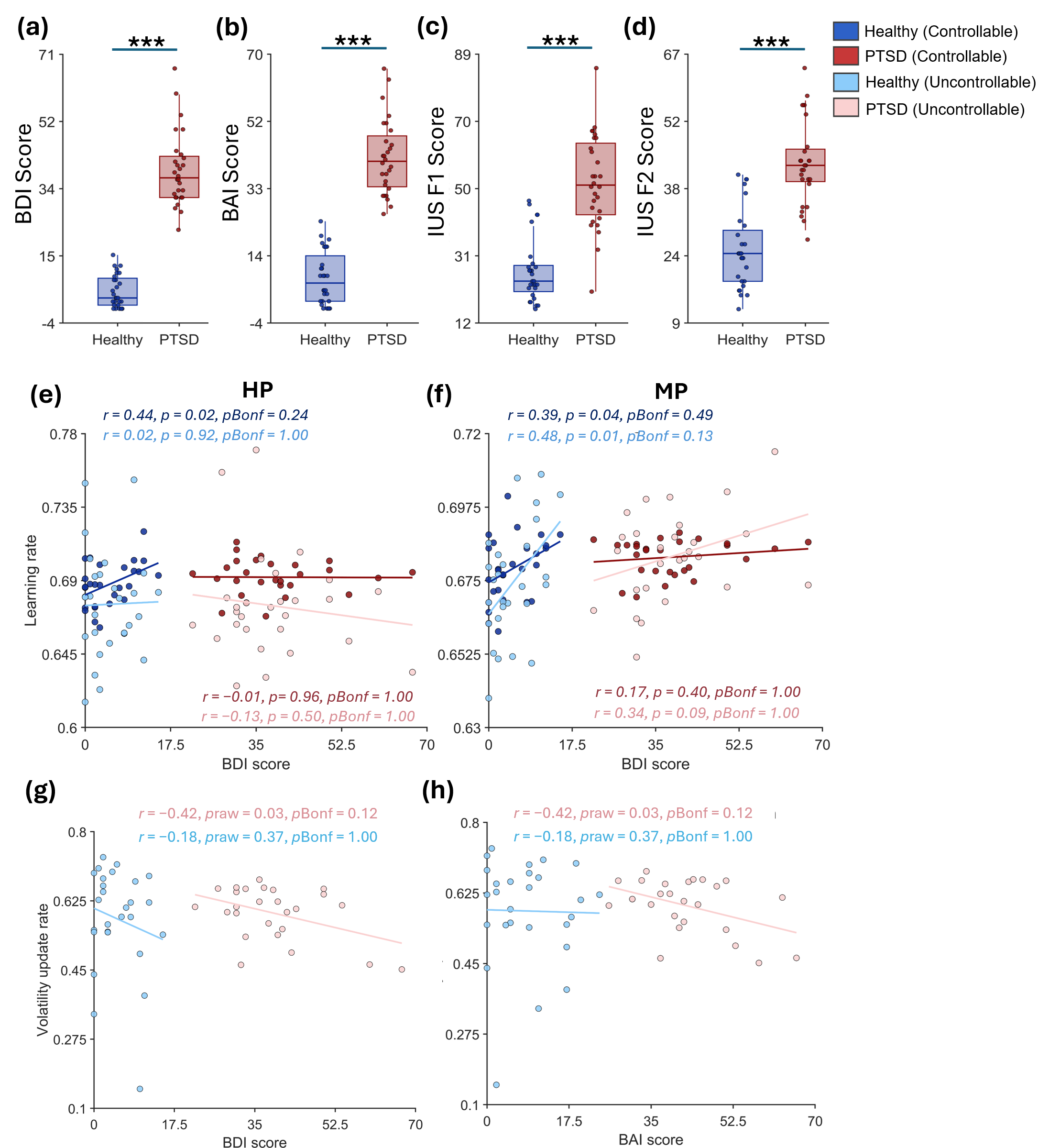

***Figure S3 | Questionnaire scores and their associations with learning dynamics in PTSD and healthy participants.*** ***(a–d)*** *Participants with PTSD had higher Beck Anxiety Inventory (BAI; a), Beck Depression Inventory (BDI; b), and Intolerance of Uncertainty Scale factor 1 (IUS-1; c) and factor 2 (IUS-2; d) scores than healthy participants (all p < 0.001). Boxes show interquartile ranges, central lines indicate medians, and points represent individual participants.* ***(e)*** *In highly predictable blocks, higher BDI scores correlated with higher learning rates in healthy participants under the controllable condition.* ***(f)*** *In moderately predictable blocks, this positive correlation was observed in healthy participants under both conditions.* ***(g, h)*** *In PTSD, higher BDI (g) and BAI (h) scores correlated with lower volatility update rates under the uncontrollable condition. None of these correlations survived Bonferroni correction. Blue represents healthy participants and red represents PTSD; dark shades indicate the controllable condition and light shades indicate the uncontrollable condition. Solid lines show linear fits. Annotations report Pearson’s r, raw p-values and Bonferroni-adjusted p-values.*

**Associations between learning rate and anticipatory skin conductance responses**

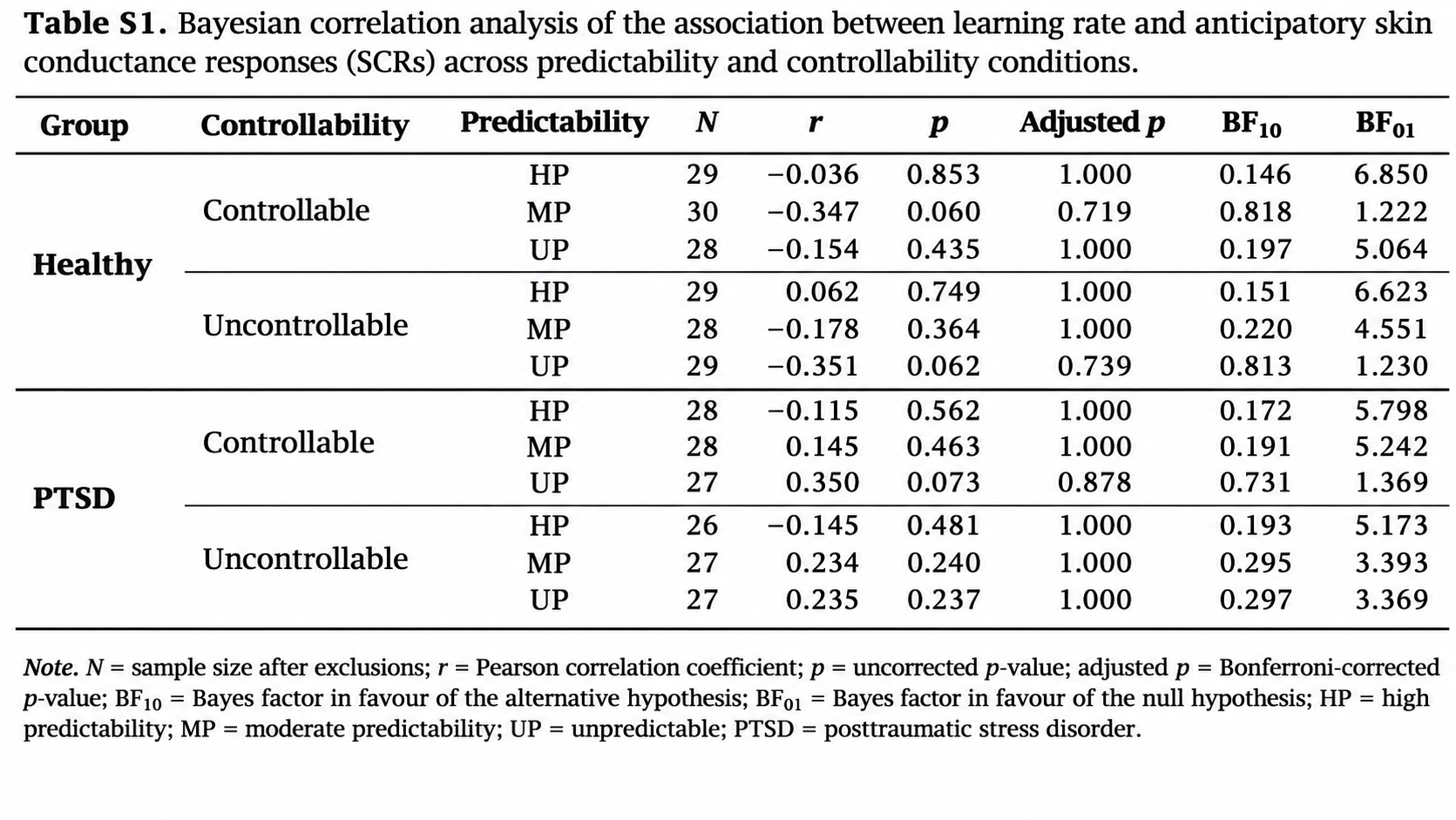
Bayesian correlation analyses provided moderate evidence against an association between learning rate and anticipatory skin conductance responses in nine of the twelve comparisons across groups and experimental conditions (BF₀₁ = 3.369–6.850; Table S1). Evidence in the remaining three comparisons was inconclusive (BF₀₁ = 1.222–1.369).

**Associations between learning rate and prediction accuracy**

In healthy participants, Bayesian correlation analyses provided substantial evidence for negative associations between learning rate and prediction accuracy under high predictability in both controllable (BF₁₀ = 94.673) and uncontrollable (BF₁₀ = 671.330) conditions. Moderate evidence for a negative association was also observed under moderate predictability in the uncontrollable condition (BF₁₀ = 3.628). In the PTSD group, evidence favoured the null hypothesis moderately in four of the six conditions (BF₀₁ = 3.485–6.820) and was inconclusive in the remaining two conditions (BF₀₁ =
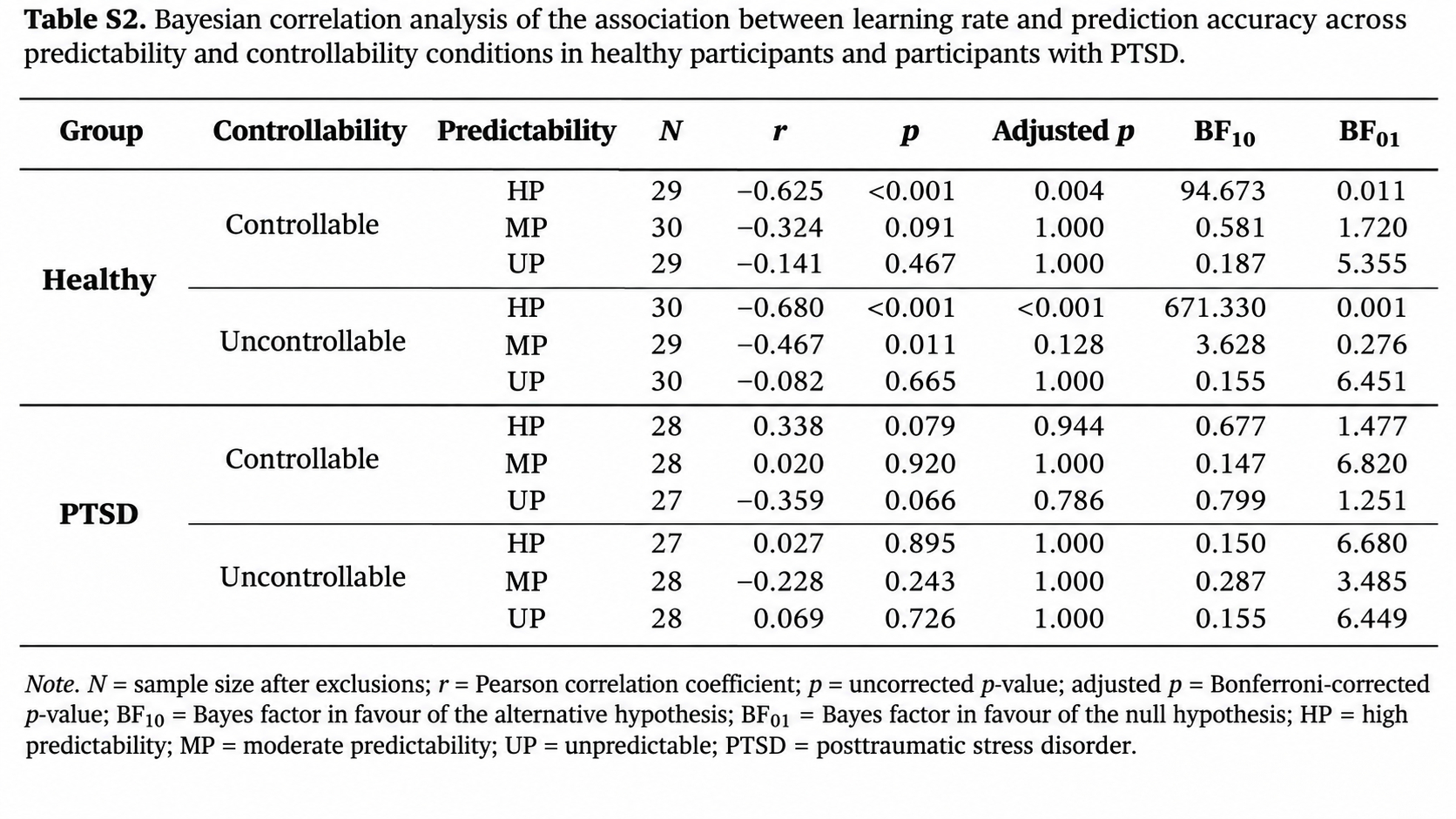
1.251–1.477; Table S2).

**Associations between learning rate and reaction time**

No significant correlations between learning rate and reaction time survived Bonferroni correction in either group (all adjusted *p* ≥ 0.352; Table S3). Bayesian correlation analyses provided moderate evidence in favour of the null hypothesis in eight of the twelve comparisons (BF₀₁ = 3.522–7.062). Weak evidence in favour of the null hypothesis was observed in two comparisons (BF₀₁ = 1.780–2.811), while the remaining two comparisons provided weak evidence in favour of the alternative hypothesis (BF₁₀ = 1.144–1.537). Overall, the analyses provided limited evidence for associations between learning rate and reaction time across predictability and controllability conditions in either group.

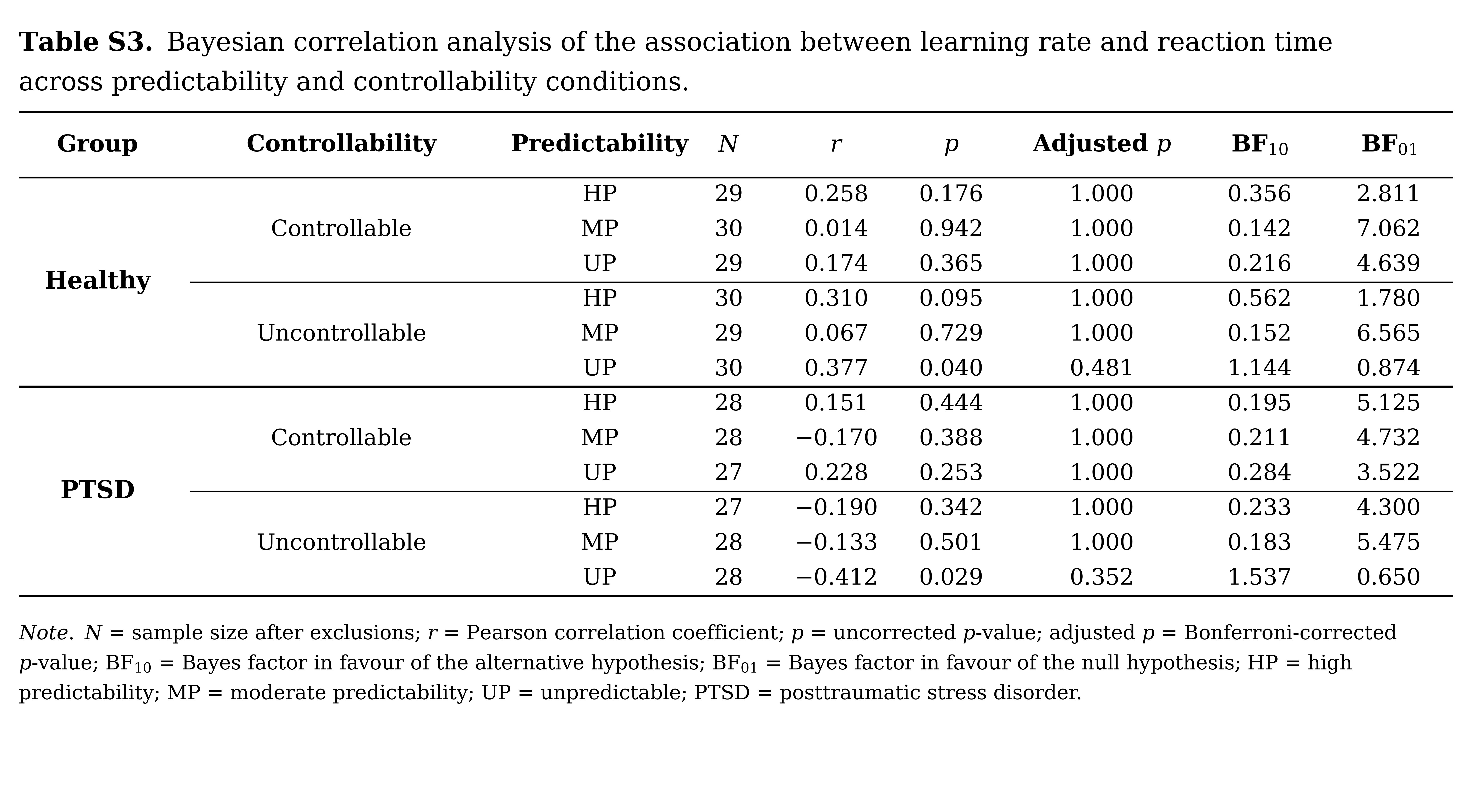
